# Personalised olfactory stimulation during sleep modulates slow-wave activity during non-rapid eye movement sleep

**DOI:** 10.64898/2026.12.17.774875

**Authors:** V. Jaramillo, E. Calzolari, M. M. Pineda, R. Hopper, D. Patel, C. Dawes, A. Keller, H. Hassanin, M. Obrist, E. Maggioni, D.-J. Dijk, C. della Monica

## Abstract

Olfactory stimulation is a candidate non-pharmacological method to modulate sleep physiology. Only few studies have evaluated the effects of olfactory stimulation on sleep physiology. This study evaluated whether subjectively perceived pleasant and unpleasant relaxing and arousing odour stimuli delivered during sleep could elicit changes in electroencephalographic (EEG) activity or heart-rate variability (HRV).

Fourteen healthy adults (7 women; mean age ± SD: 28.7 ± 5.6 years) underwent an overnight polysomnography laboratory recording. Prior to sleep, participants completed an odour personalisation session, rating 6 relaxing and 6 arousing scent blends on visual analogue scales for liking, pleasantness, familiarity, intensity, and arousal. During sleep, five olfactory conditions were delivered in randomised blocks of 120 second OFF – 30 second ON cycles: relaxing-preferred; relaxing-not-preferred; arousing-preferred; arousing-not-preferred; and no-scent. Changes in EEG spectral power and HRV were evaluated by comparing ON (5-30 s after stimulation onset) and OFF analysis (30-5 s before stimulation onset) windows.

During NREM sleep, a significant effect of condition on slow-wave activity was observed in frontocentral electrodes. Both arousing conditions were associated with a reduction in slow-wave activity. No significant odour-dependent overall effect on spindle power or HRV were found, however, there was a significant reduction in spindle power for the arousing-not-preferred and no-scent conditions and an increase in LF power for the arousing not-preferred condition.

Brief, repeated, contact-free, olfactory stimulation during sleep is feasible and produces odour-dependent modulation of slow-wave activity in NREM sleep. Future work should extend this exploration into the impact of personalised scent-based interventions on functional outcomes.

**Statement of Significance:** Whether odours can shape the sleeping brain in a personalised way is a question with both mechanistic and translational relevance. Existing studies have used generic stimuli, various delivery methodologies and reached mixed conclusions. We show, in a highly controlled, within-night protocol, that brief presentations of arousing odours selectively suppress slow-wave activity during NREM sleep, while relaxing odours and no-scent controls do not. The lack of concurrent odour-dependent changes in heart-rate variability suggests stronger cortical than autonomic engagement - though the increase in LF power for arousing-not-preferred odours indicates a potential autonomic involvement. These findings could lead to the further development of personalised olfactory interventions during sleep and identify slow-wave activity as a tractable target for sensory modulation during sleep.

## Introduction

Sleep supports cardiovascular, metabolic, immune, and cognitive function, and chronic sleep disturbance is associated with a wide range of adverse outcomes for both mental and physical health^1–3^. Approximately one third of adults report difficulty obtaining sufficient or restorative sleep, and there is sustained interest in non-pharmacological strategies that can reliably modify sleep quality or its underlying physiology^4^.

One such candidate strategy is olfactory stimulation. The olfactory system has direct projections to limbic and paralimbic structures and, as such, can trigger responses in brain areas involved in emotional, behavioural, and autonomic regulation. During wakefulness, olfactory stimuli can modulate variables regulated by the autonomic nervous system (ANS) including heart rate, respiratory frequency, skin conductance, and skin blood flow and temperature^5–9^. These autonomic effects are tightly correlated with the perceived hedonic valence and perception of the odour such as perceived pleasantness, arousal, intensity, and familiarity, suggesting that the same stimulus may evoke different responses in different individuals^6,8,10^.

Translation of these findings to sleep has yielded less consistent results. Despite documented reciprocal relationships between sleep and olfaction^11^, it remains unclear which features of olfactory stimulation drive effects on sleep, and to what extent these effects arise from the interaction between odour identity (i.e. the specific odour presented), physicochemical composition (e.g., specific compounds such as linalool, which has shown sedative effects in mice^12^, or mixture composition), and perceptual and hedonic characteristics (such as valence, arousal, familiarity, liking, perceived intensity, and trigeminal properties), and delivery parameters such as timing, concentration, exposure duration, and frequency. Some studies suggest that odours such as lavender, vanilla, and rose can modulate subjective sleep quality, sleep structure, and sleep onset^13–19^. Perl and colleagues showed in a between-participant, single night design that single, prolonged odour presentations during non-rapid eye movement (NREM) sleep can increase delta (0.5-4 Hz) and slow spindle (9-12 Hz) power proportionally to the duration of the stimulus, but that the effect was independent of the odorant used^20^. Targeted memory reactivation paradigms, in which odours associated with learned material are delivered during slow-wave sleep, can increase slow oscillations and spindles and improve declarative memory consolidation^21–25^. However, studies of nocturnal odour exposure have reported mixed effects on dream emotions and sleep quality, and the contribution of perceived pleasantness, familiarity, and intensity of olfactory stimuli to sleep modulation remains disputed^26–30^. Studies investigating the relationship between the hedonic characteristics of odorants and sleep have predominantly employed odours that are generally perceived as pleasant or unpleasant at a population level, without accounting for interindividual variability in subjective hedonic evaluation and odour preference. Yet, odour preferences are highly individual and shaped by personal memories, cultural context, emotional state and learned associations. As such, personalised olfactory stimuli may provide a more effective intervention, potentially leading to greater improvements in sleep quality and structure.

Here we explored the effects of personalised odour stimuli of both relaxing (lavender-based) and arousing (peppermint-based) scent blends on electroencephalogram (EEG) activity and heart rate variability (HRV) in healthy young adults. Specifically, we explored the impact of preferred vs non-preferred odour variants, of both relaxing (lavender-based) and arousing (peppermint-based) categories. We aimed to test whether the two odour categories and preference would differentially influence sleep.

## Methods

### Ethical procedures

The study (OW01) received a favourable opinion from the University of Surrey Ethics Committee (Ref: 1323) and was conducted in accordance with the Declaration of Helsinki and the principles of Good Clinical Practice at the Surrey Sleep Research Centre between 30 April and 20 June 2025. Written informed consent was obtained from all participants before any study procedures were performed. Personal data were processed in accordance with the UK Data Protection Act 2018 and the General Data Protection Regulation. Participants were compensated for time and inconvenience.

### Participants

Participants were self-reported healthy adults aged between 20 and 40 years, with a body mass index (BMI) between 18 and 30 kg·m⁻², inclusive. Participants were identified from the Surrey Clinical Research Facility volunteer database. Key exclusion criteria were diagnosed sleep disorders, chronic respiratory or olfactory conditions, current use of sleep-affecting medication, hypersensitivity to fragrance components, nicotine use within the preceding six months, mouth breathing during sleep, pregnancy, and significant neurological or psychiatric conditions. Participants agreed to abstain from caffeinated and alcoholic drinks for 24 h before the laboratory visit and from perfumed personal-care products on the day of admission.

### Screening and home monitoring

At an in-person screening visit (Day -42 to -7), eligibility was confirmed through measurements (height, weight, BMI, vital signs) and completion of questionnaires: medical history, Epworth Sleepiness Scale^31^, Pittsburgh Sleep Quality Index^32^, Berlin questionnaire^33^, and a bespoke olfactory assessment^34^. An alcohol breath test and urinary drug-of-abuse and pregnancy screens were also performed. For at least seven days prior to the laboratory session, participants completed daily sleep diaries^35^ and wore a wrist actigraph (Actiwatch-64, Philips Respironics).

### Laboratory session

Participants were admitted to the Surrey Sleep Research facilities in the late afternoon. After eligibility was reconfirmed (alcohol breath test, drug-of-abuse screen, absence of nasal/throat symptoms), each participant completed a 30-min odour personalisation procedure (see Olfactory stimulation and personalisation).

Following a light evening meal, participants were equipped for clinical video-polysomnography (PSG) using American Academy of Sleep Medicine (AASM) compliant montages and a SOMNOmedics sleep-recording system (SOMNOmedics, Germany). Before lights off, participants completed the Karolinska Sleepiness Scale^36^ and two visual-analogue items from the Bond-Lader scale^37^ (sad-happy; calm-agitated). They were then offered a 9-h sleep opportunity (with timing individualised to habitual sleep timing at home) in a dark, temperature-regulated, and sound-attenuated bedroom. Olfactory stimulation was delivered during the sleep opportunity (see Olfactory stimulation and personalisation). Upon waking, participants completed their sleep diary, the Leeds Sleep Evaluation Questionnaire^38^, a dream questionnaire, an item-level questionnaire about whether and how they had perceived odours during the night, and the same pre-sleep mood and sleepiness measures.

### Olfactory stimulation and personalisation

Five olfactory conditions were delivered during the sleep opportunity: (i) relaxing-preferred; (ii) relaxing-not-preferred; (iii) arousing-preferred; (iv) arousing-not-preferred; and (v) no-scent (vehicle airflow only). Relaxing and arousing odours consisted of lavender- and peppermint-based mixtures, respectively. Lavender and peppermint were chosen as the basis for the relaxing and arousing odour categories, respectively, based on previous literature suggesting that lavender, and in particular its main constituent, linalool, is associated with relaxation and reduced physiological arousal^12,18–20^, whereas peppermint is associated with heightened alertness and arousal^14,39,40^. During personalisation, each participant was seated 30 cm from a bespoke scent delivery device and was exposed to 12 different odours, six "relaxing", six "arousing", which consisted respectively of a lavender or a peppermint mixture base overlaid with a secondary note. These secondary notes overlaid to the two principal bases were tested in this study, leading to a selection of 12 scents that were unique and clearly distinguishable from one another. The twelve odours were organised in two cartridges, one containing six lavender-based/relaxing blends, and the other containing six peppermint-based/arousing blends. The order in which the two cartridges were presented was counterbalanced across participants. Within each cartridge, the six odours were presented 3 times, in a randomised order, resulting in a total of 36 odour presentations per participant. A 3-second countdown preceded each odour presentation. Each presentation lasted 20 seconds, during which heart rate and skin conductance were recorded. After every presentation, participants used 0-100 visual analogue scales to rate liking, pleasantness (valence), familiarity, intensity, and arousal. All ratings provided for each stimulus presentation by each participant are reported in Supplementary Table 1. For each category, the exemplars with the highest and lowest liking ratings and with a mean intensity rating of at least 10 out of 100 were selected respectively as the "preferred" and "not-preferred" stimuli for that participant. These are reported in Supplementary Table 2. Physiological metrics such as tonic and phasic skin conductance, skin conductance response amplitude, interbeat interval, SDNN (standard deviation of NN intervals) and respiratory rate were inspected alongside the subjective ratings to provide a more comprehensive characterization of the physiological response to each odour (Supplementary Materials & Supplementary Table 1). These measurements however were not used as selection criteria for the final odour set.

During the sleep opportunity, odours were delivered with a bespoke multi-channel odour delivery device (see Supplementary Materials, Supplementary Figure 1-2). Synthetic odorant compounds (Sigma-Aldrich; The Perfumers Apprentice) were combined to produce fragrance mixtures. Four to six drops (∼200-300 µL) of each mixture were applied to a sponge in each channel of the odour delivery device. Airflow was used to deliver the odour stream, so that participants were not in direct contact with the liquid odorant. The device falls within International Fragrance Association category 12 (products not intended for direct skin contact). An additional electrical sinusoidal signal was sent from the device to the polysomnography, encoding stimulation onset and offset and the active condition by using distinct frequencies (Supplementary Table 3).

Each stimulation block contained one trial of each of the five conditions in a randomised order. Each trial consisted of a 120 s OFF (no stimulation) window followed by a 30 s ON window during which the stimulation was delivered (Figure 1). The duration of the OFF window was chosen based on a characterisation of odour intensity in the sleep lab following 30 s of stimulation using a photo-ionisation detector and subjective perception of odours by participants (see Supplementary Materials, and Supplementary Figure 3). Stimulation began when the participant first entered stage 2 NREM (N2) sleep (online assessment by PSG) and continued until final awakening.

**Figure 1.**
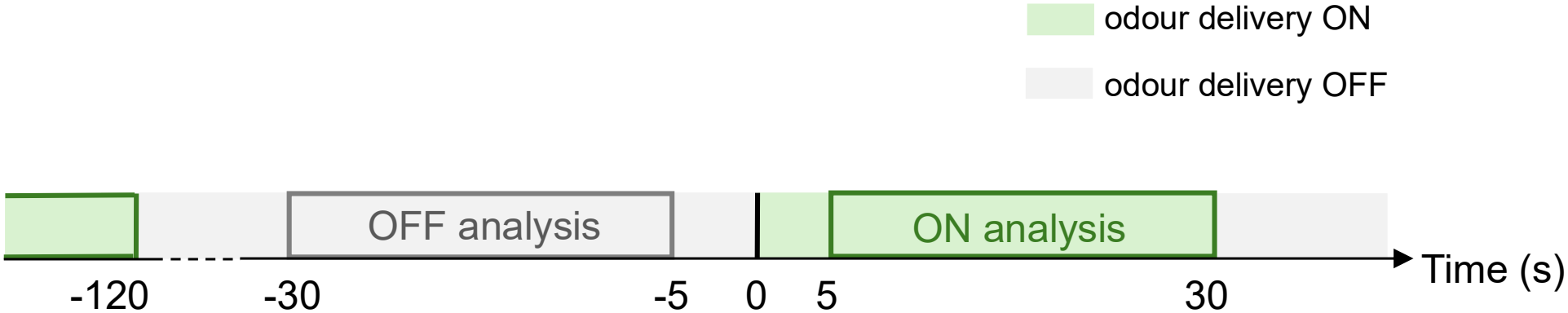
Schematic of one stimulation trial. Five conditions (relaxing-preferred, relaxing-not-preferred, arousing-preferred, arousing-not-preferred, no-scent) were delivered in randomised order; each trial consisted of 120 s OFF followed by 30 s ON. Stimulation began when the participant first entered N2 sleep and continued until final awakening. For ON / OFF comparisons only seconds –30 to –5 s relative to stimulation onset were included for the OFF window and +5 to + 30 s for the ON window. Trials were retained when both windows contained ≥ 5 s of artefact-free EEG and fell entirely within NREM (N2+N3) or REM sleep.

### Data analysis

For the odour stimulation, two analysis windows were defined per trial: an OFF window from -30 to -5 s relative to stimulation onset, and an ON window from +5 to +30 s after onset (Figure 1). A trial was retained for analysis if both windows contained ≥5 s of artefact-free data and if both windows fell entirely within the same sleep stage (NREM or REM). Trials were assigned to NREM or REM accordingly.

EEG data were high-pass filtered (0.1 Hz followed by 0.7 Hz) and notch-filtered (50 Hz, 100 Hz). Sleep was scored visually in 30-s epochs to AASM criteria using Domino software (SOMNOmedics, Germany) by a registered polysomnographic technologist. Sleep parameters were extracted using SSRC_SleepStatistics (version V1.0)^41^. Artefacts and poor quality channels were identified by visual inspection with Hd-SleepCleaner^42^ using power thresholds in the 1-4 Hz and 20-30 Hz bands. Power spectral density was computed in 5-s epochs (Hamming window, no overlap, 0-30 Hz at 0.2 Hz resolution) using the pwelch function.

Electrocardiogram (ECG) data was processed in PhysioZoo (https://physiozoo.com). R-peaks were detected with the wjqrs algorithm; artefacts were identified by visual inspection and R-peaks during these periods removed. Only RR intervals between 0.28 and 2.40 s were retained as normal-to-normal (NN) intervals. For each ON and OFF window, the following heart rate variability (HRV) metrics were calculated: average NN-interval (AVNN) as a measure of heart rate, high frequency (HF, 0.158 - 0.588 Hz) and low frequency (LF, 0.046 - 0.158 Hz) power as indicators of parasympathetic and sympathetic nervous system activity, respectively (using the ‘Welch’ method and hrv_time and hrv_freq Physiozoo functions).

### Statistical analysis

To evaluate effects of category and preference on subjective ratings and physiological metrics during the personalisation session, a series of linear mixed-effects models of the form Y ∼ category × preference + (1 | participant) were fitted by restricted maximum likelihood (‘fitlme’ in MATLAB) for each dependent variable Y (category = relaxing/arousing, preference = preferred/not preferred). The fixed effects of category, preference, and their interaction were tested using ‘coefTest’. For significant interactions, six post-hoc pairwise comparisons were performed, with p-values corrected for multiple comparisons using false discovery rate (FDR) correction.

To evaluate the effects of stimulation on sleep, primary analyses focused on the comparison between the 5 stimulation conditions. Power and HRV changes were calculated as ratios between ON and OFF analysis windows and log-transformed. Linear mixed-effects models of the form ‘power_change/HRV_change ∼ condition + (1 | participant)’ were fitted by restricted maximum likelihood (‘fitlme’ in MATLAB). The fixed effect of condition was tested by analysis of variance of the fitted model (‘anova’). For a significant effect of condition, post-hoc pairwise comparisons were made using paired t-tests and fdr-corrected. To evaluate whether power/HRV changes were significant, we computed one-sample t-tests for each condition. For the exploratory preferred-versus-not-preferred contrast, a two-level model was used: ‘power_change ∼ category * preference + (1 | participant)’.

The significance threshold was α = 0.05; trends are reported at α = 0.10. No adjustments for multiple comparisons across electrodes or frequency bins were applied in this exploratory study, and descriptive effect sizes are reported alongside test statistics. Averages are expressed as mean ± SD.

## Results

### Participants and sleep architecture

Fourteen participants (7 women; age: 28.7 ± 5.6 y; BMI 24.0 ± 2.5 kg·m⁻²) completed the overnight session (Table 1). Baseline daytime sleepiness was normal (ESS 3.3 ± 2.5; all <10) and subjective sleep quality was generally good (PSQI 3.6 ± 1.6; two participants scored 6). Home sleep monitoring via actigraphy was available for 6-14 (10.0 ± 3.9) nights for each participant. At-home self-reported sleep duration was 7 h 04 min ± 1 h 44 min, and actigraphic assumed sleep was 7 h 13 min ± 1 h 03 min, with sleep efficiency of 86.9% ± 10.0%. In the laboratory, polysomnographic total sleep time was 471.3 ± 45.5 min (∼7 h 51 min), with N1 9.7%, N2 48.9%, N3 23.2%, and REM 18.2% of total sleep time; sleep efficiency was 87.3% ± 8.4%, closely matching at-home actigraphy. Sleep onset latency was 7.6 ± 5.8 min; latency to persistent sleep was 19.1 ± 22.4 min; wake after sleep onset was 60.9 ± 45.8 min; the apnoea-hypopnoea index was negligible (0.23 ± 0.67·h⁻¹; Table 2).

**Table 1.** Demographic, screening, and baseline characteristics of the participants (n = 14).

| **Variable** | **Mean ± SD** | **Range** |
|---|---|---|
| Age (y) | 28.7 ± 5.6 | 20-39 |
| Body mass index (kg·m<sup>−2</sup>) | 24.0 ± 2.5 | 19.5-28.9 |
| Pittsburgh Sleep Quality Index | 3.6 ± 1.6 | 1-6 |
| Epworth Sleepiness Scale | 3.3 ± 2.5 | 0-6 |
| Systolic blood pressure (mmHg) | 108.4 ± 7.8 | 94-120 |
| Diastolic blood pressure (mmHg) | 65.9 ± 4.8 | 56-72 |
| Heart rate (bpm) | 53.4 ± 8.4 | 38-69 |
| Oral temperature (°C) | 36.5 ± 0.7 | 34.6-37.2 |
| Respiratory rate (bpm) | 15.1 ± 1.8 | 12-18 |

**Table 2.** Polysomnographically derived sleep variables during the laboratory night (n = 14).

| **Variable** | **Mean ± SD** |
|---|---|
| Sleep onset latency (min) | 7.6 ± 5.8 |
| Latency to persistent sleep (min) | 19.1 ± 22.4 |
| Total sleep time (min) | 471.3 ± 45.5 |
| Sleep efficiency (%) | 87.3 ± 8.4 |
| N1 (% of TST) | 9.7 ± 4.7 |
| N2 (% of TST) | 48.9 ± 6.7 |
| N3 (% of TST) | 23.2 ± 7.6 |
| REM (% of TST) | 18.2 ± 2.7 |
| Wake after sleep onset (min) | 60.9 ± 45.8 |
| REM latency (min) | 107.8 ± 35.3 |
| Apnoea-hypopnoea index (·h<sup>−1</sup>) | 0.23 ± 0.67 |
| Periodic limb movement index | 0 ± 0 |

### Odour categories and personalisation

The a priori categorisation of lavender-based and peppermint-based odours as relaxing and arousing, respectively, was based on previous literature^12,14,18–20,39,40^. Surprisingly, there was no significant difference in subjective arousal and intensity ratings between odour categories (Figure 2A and 2B; Supplementary Table 4). Yet, there were significant differences in objective measures of arousal, in particular, in electrodermal activity measures (Figure 2C and 2D; Supplementary Table 4-5). Both the number of skin conductance responses and tonic skin conductance were higher during peppermint-based (arousing) than lavender-based (relaxing) odour stimulation. These findings provide physiological support for the predefined categorisation of the two odour categories, despite the absence of a corresponding category effect in subjective arousal ratings.

**Figure 2.**
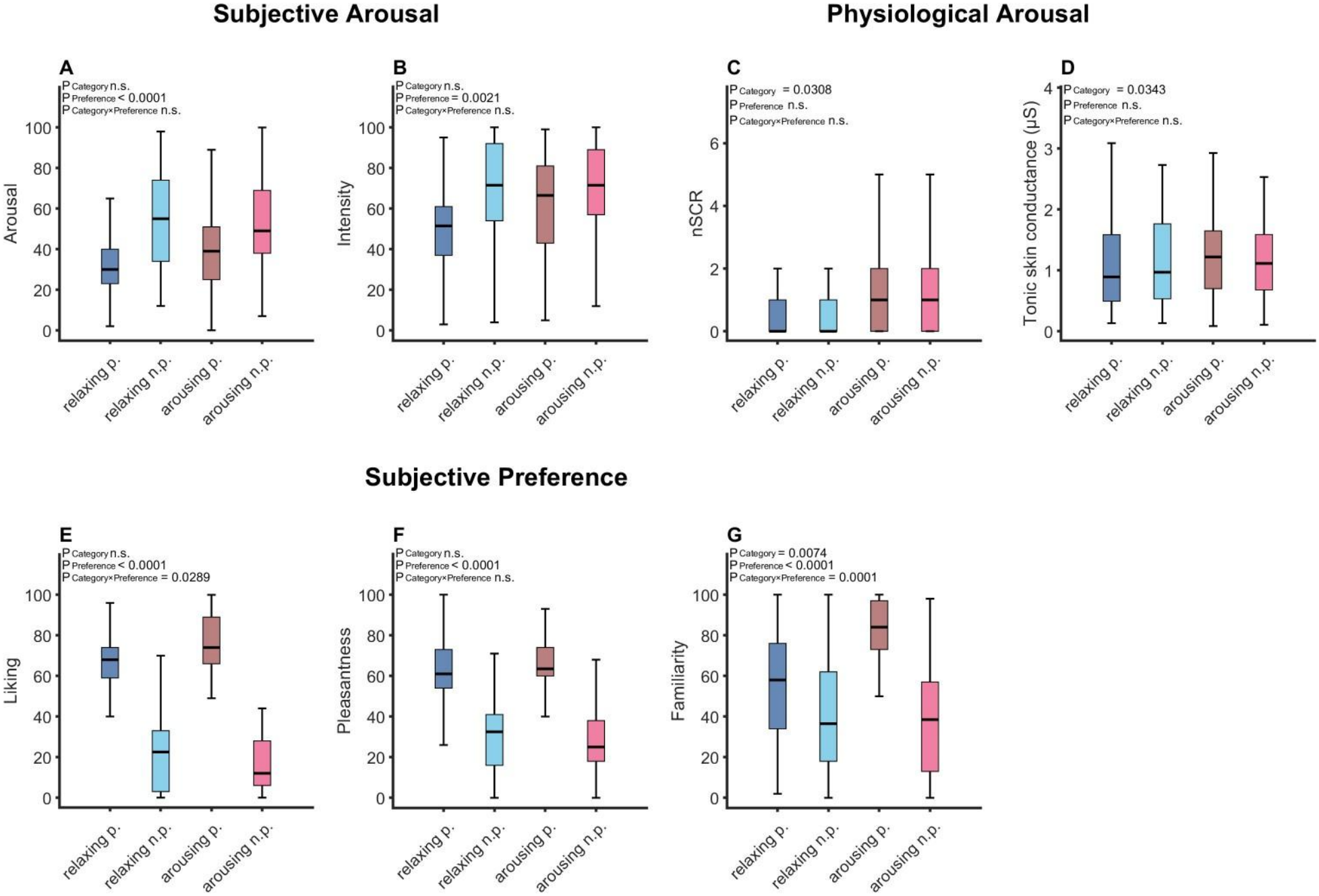
Subjective ratings and physiological arousal measures recorded during personalisation session. Average subjective arousal (A) and subjective intensity (B) ratings, by type of stimulus. Physiological arousal as number of skin conductance responses (nSCR, C) and tonic skin conductance (D), by type of stimulus. Average subjective liking (E), pleasantness (F), and familiarity (G) ratings, by type of stimulus.

As expected from the selection of odours, liking and pleasantness ratings were substantially higher for preferred than for not-preferred odours (Figure 2E and 2F; Supplementary Table 4-5;), confirming the intended distinction between the two preference categories. Preferred odours were also rated more familiar (Figure 2G; Supplementary Table 4-5;).

### Stimulation delivery and trial yield

The ON and OFF durations conformed closely to specification across all five channels (ON 29.96-30.05 s; OFF 119.88-119.97 s). Technical issues affected participant OW_04, leading to a reduced number of trials (4-7 in NREM and 0-2 in REM) and this participant was therefore excluded from EEG and HRV analyses. The number of trials per condition per participant for NREM and REM sleep are given in Supplementary Tables 6 and 7. After data processing, on average 23.2 ± 6.4 (SD) NREM trials per condition per participant and 5.6 ± 1.7 REM trials per condition per participant were obtained. Due to the low number of trials per condition, no analyses are presented for REM sleep.

### Effects of olfactory stimulation on NREM EEG

Topographical analysis revealed a significant effect of condition on slow-wave (1-2 Hz) activity during NREM sleep at electrodes F4 and C4 and a trend at electrode F3 (Figure 3A & Suppl. Table 8). When averaging across these electrodes, there was a significant effect of condition on the change in slow-wave activity (F_4,60_ = 8.20, p < 0.001; Figure 3B-C). Pairwise comparisons showed a significant reduction in slow wave activity for both arousing conditions compared to both relaxing and no scent conditions (Suppl. Table 9), suggesting a differential effect on slow-wave activity depending on odour category. One-sample t-tests showed a significant power change only for arousing odours. In particular, arousing odours produced a slow-wave activity reduction, ∼11 % relative to the OFF window for preferred and ∼-9 % for not preferred odours (mean power change arousing preferred: –11.4 ± 12.4 %, t_12_ = -3.32, p = 0.006, Cohen’s d = - 0.92; mean power change arousing not-preferred–8.58 ± 11.4 %, t_12_ = -2.64, p = 0.022, Cohen’s d = -0.73), whereas relaxing odours and the no-scent control showed no change (all p > 0.1 Suppl. Table 10).

**Figure 3.**
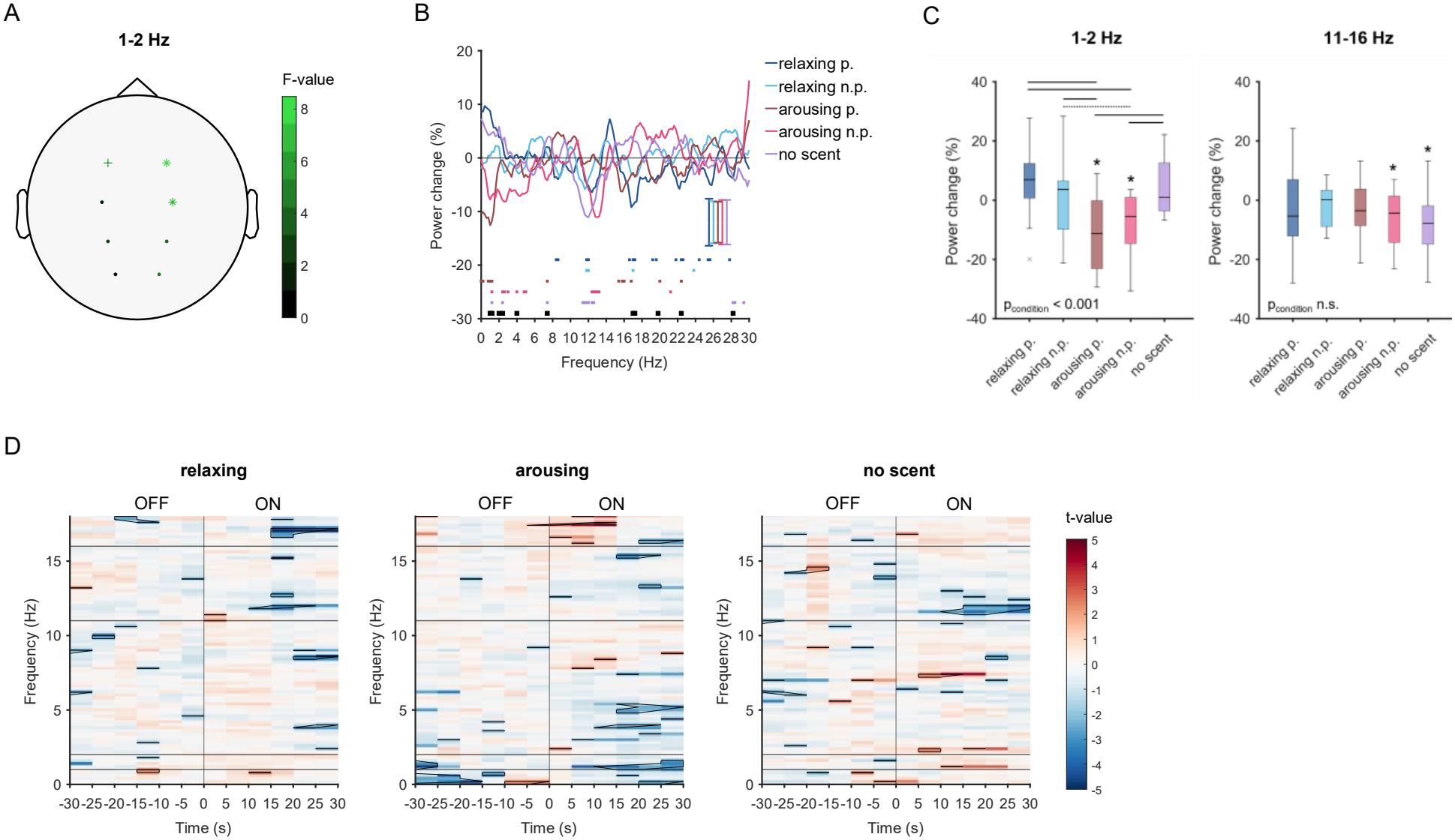
Effects of olfactory stimulation on EEG power during NREM sleep. (A) To evaluate effects of stimulation on power change the following linear mixed effects (lme) model was run for each electrode: power_change ∼ condition + (1 | participant). F-values for the effect of condition are plotted at each electrode; stars mark electrodes with p < 0.05, cross marks electrode with p < 0.1. Dots mark electrodes with p > 0.1. (B) Power change averaged across the electrodes with p < 0.1 in (A) and across participants, across the 0-30 Hz spectrum (0.2 Hz resolution, smoothed using 1 Hz moving average). Error bars show the averaged standard error of the mean across all frequency bins. The same lme as in (A) was run for each frequency bin. Black bars indicate frequency bins with a significant effect of condition (p < 0.05). Coloured bars indicate within-condition deviations from zero (one-sample t-test, p < 0.05). (C) Slow-wave (1-2 Hz) and spindle (11-16 Hz) band-averaged power changes by condition (averaged across same electrodes as in (B)); the same lme as in (A) was computed to evaluate power changes within these frequency bands. p-values are shown for the effect of condition (1-2 Hz). Stars denote significant deviations from zero (one-sample t-test, p< 0.05) and horizontal bars indicate significant pairwise comparisons (paired t-test, p< 0.05 solid line, p < 0.1 dashed line, fdr-corrected). (D) Time-frequency representation of within-condition power changes (one-sample t values; red, increase; blue, decrease). Data was smoothed using a 10 s (preceding current sample) moving average. Areas with black borders are significant at p < 0.05. The vertical line denotes odour onset; horizontal lines mark the 1-2 Hz and 11-16 Hz bands.

Time-frequency analysis indicated that the slow-wave power reduction emerged ∼5 s after odour onset and persisted to the end of the 30-s ON window (Figure 3D).

In the spindle band (11-16 Hz), the linear mixed effects model showed no significant effect of condition for any of the electrodes (Suppl. Table 11). When averaging across the same electrodes as for slow wave power, there was no significant effect of condition (p > 0.6). One-sample t-tests showed a significant reduction in arousing-not-preferred and no-scent conditions (mean power change arousing-not-preferred: -6.51 ± 10.0 % t_12_ = -2.39, p = 0.034, Cohen’s d = -0.66; mean power change no-scent: -7.37 ± 10.7 % t_12_ = -2.57, p = 0.025, Cohen’s d = -0.71) (Suppl. Table 12).

### Preferred versus not-preferred odours during NREM

To further compare preferred versus not-preferred odours and their effects on slow wave activity, we ran a 2-level linear mixed effects model including odour category (relaxing/arousing) and preference (preferred/not-preferred) and their interaction as predictors of power changes. There was a significant effect of odour category across the same electrodes that showed an effect of condition in the previous analysis (F3, F4 and C4). There was no significant effect of preference or an interaction between category and preference for any of the electrodes, though electrode F4 showed a trend for an interaction (Suppl. Table 13). Yet, pairwise comparisons did not show significant differences between preferred and not-preferred odours for neither relaxing nor arousing stimuli in this electrode after fdr-correction (Suppl. Figure 4 & Suppl. Table 14).

### Heart rate variability

There was no significant effect of condition on AVNN, HF power, or LF power in NREM (all p > 0.1) sleep (Figure 4, Suppl. Table 15). However, there was a significant increase in LF power for the arousing-not-preferred condition (mean power change +48.4 ± 49.9 % t12 = 3.29, p = 0.006, Cohen’s d = 0.91) but no other changes in HRV metrics (Supplementary Tables 16-18).

**Figure 4.**
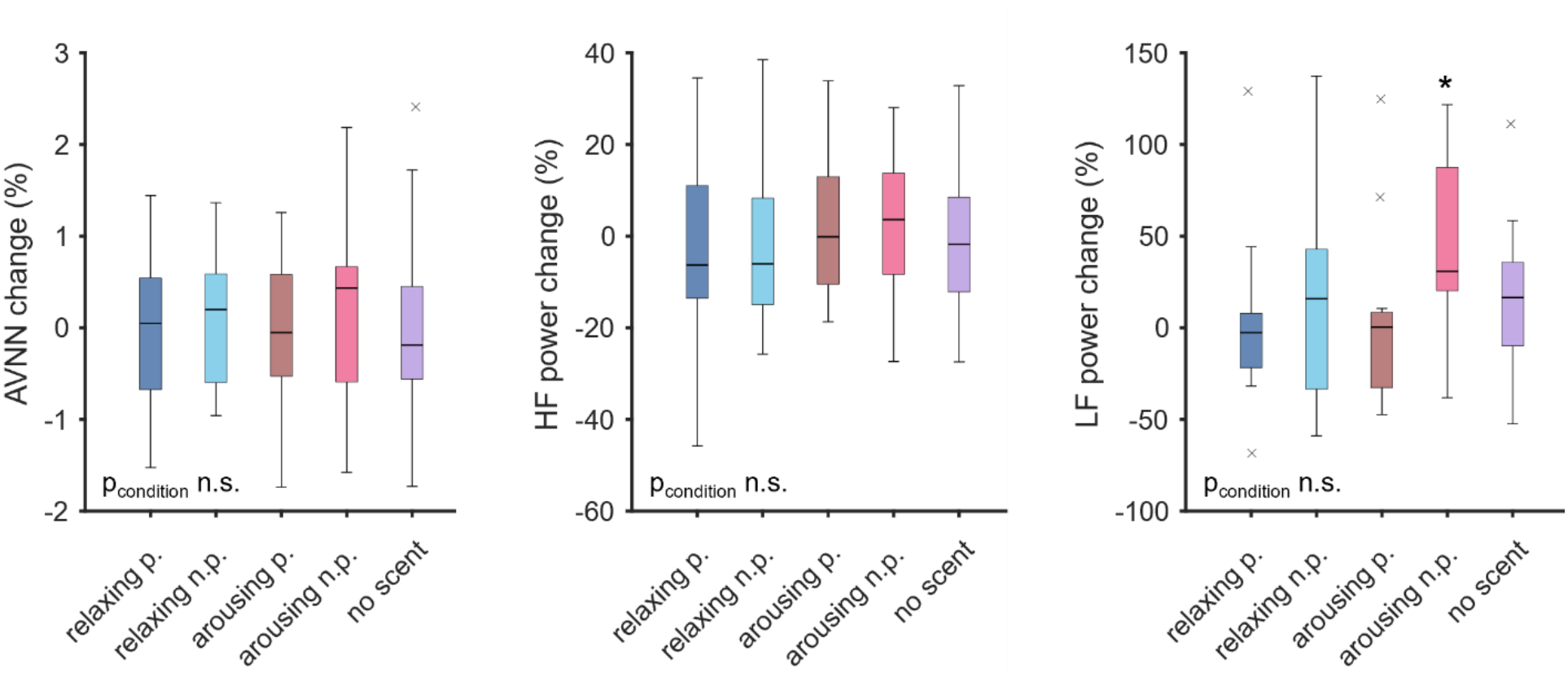
Effects of olfactory stimulation on heart-rate variability metrics during NREM sleep. AVNN (average of normal-to-normal intervals), HF (high-frequency power, 0.158-0.588 Hz), and LF (low-frequency power, 0.046-0.158 Hz) changes are shown by condition. No significant effect of condition was observed in any of the HRV metrics. Star indicates a significant deviation from zero (one-sample t-test, p < 0.05).

### Subjective experience of sleep and odours

Overnight self-report indicated that the laboratory environment increased sleep onset latency (17.5 vs 12.0 min at home) and the duration of nocturnal awakenings (20.1 vs 7.0 min) but did not materially change subjective sleep quality (2.79 vs 2.37 on a 1-5 scale). Leeds Sleep Evaluation Questionnaire scores indicated mild effects of sleeping in the laboratory on getting to sleep and sleep continuity, but participants reported finding it easier than usual to wake up and felt alert on waking. Participants reported perceiving on average 3.1 ± 1.6 distinct scents during the night, with high liking and familiarity ratings for the first one or two scents recalled. No participant reported dreaming about an odour, and no participant rated their dreams as more pleasant or unpleasant than usual. No adverse events were reported.

## 4. Discussion

In this within-night, within-participant study we investigated whether brief, repeated personalised olfactory stimulation can modify sleep physiology in healthy adults. We observed odour-dependent modulation of EEG activity in response to the odour delivery. Specifically, arousing odours reduced slow-wave activity (1 - 2 Hz) during NREM sleep, with effects emerging ∼5 s after stimulus onset and persisting across the 30-s ON window whereas no changes were observed for relaxing and no odour delivery. These odour-dependent effects were observed across frontal-central regions but not in parietal and occipital regions. By contrast, there was no odour-dependent stimulation effect in the spindle range (11-16 Hz). The contrast between odours that the participant liked and disliked within each category did not yield differences in slow-wave responses. No significant odour-dependent effects on HRV were observed in NREM sleep though there was an increase in LF power for arousing-not-preferred odours - potentially indicating arousing effects on the autonomous nervous system for this odour. The absence of odour-dependent effects on HRV could suggest that longer or more intense odour stimulation is required to elicit changes for the conditions that did not show any changes or that all odours influence autonomous nervous system function in the same manner in this sleep state.

The observed arousal-specific reduction of slow-wave activity is consistent with the a priori categorization of lavender-based odours as relaxing and peppermint-based odours as arousing^12,14,18–20,39,40^, supporting the differential arousal profiles of the two odour families in NREM sleep. However, we did not observe a significant modulation of slow-wave activity by odour preference.

In contrast to the present findings, Perl and colleagues reported increases in delta and spindle power following odour stimulation, an effect observed irrespective of odour valence (i.e., both pleasant and unpleasant odours) ^20^. In the present study slow-wave activity showed a selective reduction specifically in response to arousing odours. This discrepancy may be attributable to several methodological differences between the studies. Firstly, Perl et al. delivered a single odour during shorter periods and longer breaks in-between (5-20 s ON and 9-15 min OFF) and assessed its effect on the 30 s after compared to the 30 s preceding onset, whereas our paradigm sampled many conditions (including a no-scent control) per participant and excluded the 5-s before and after onset which could be confounded by other sensory experiences. Furthermore, the spindle range used by Perl et al. was relatively low (9-12 Hz) whereas we used the more commonly used higher range (11-16 Hz) to avoid including changes in alpha activity. Lastly, Perl and colleagues used a small nasal mask connected to an olfactometer for stimulus delivery, whereas in the present study the odours were delivered via a contact-free diffusion system, with the tubing outlet positioned approximately 60-65 cm from participants’ faces. As a result, the effective concentration of odorants reaching the nose may have been more variable in our study than in a mask-based delivery system. Conversely, the highly localized airflow delivered directly to the nostrils through a nasal mask in Perl at al., may itself contribute to a sensory stimulation, potentially reducing the specificity of responses to different odour categories.

Another study used a cueing paradigm and showed an increase in the duration and rate of sleep spindles during NREM sleep, as well as an increase in the amplitude of slow oscillations^25^.

Mechanistically, brief olfactory inputs reaching the limbic system during NREM sleep could transiently increase cortical excitability and reduce thalamocortical synchrony, with the net effect of attenuating slow-wave power during stimulation. The fact that this attenuation was specific to the arousing odours category, rather than to the act of stimulation itself, supports a content-specific rather than a stimulus-onset-specific account. The simultaneous increase in LF power for arousing-not-preferred odours but not for any of the other odours suggests that the autonomic projections of the same arousal system were only engaged for this odour at the dose tested. Alternatively, these data may indicate that autonomic effects for the other conditions were too small or slow to capture in our relatively short stimulation windows. Together, these observations are consistent with stronger cortical than autonomic engagement, at the brief stimulus durations used.

In the spindle range, we did not detect a primary effect of condition, but we did observe a decrease in spindle power for the arousing-not-preferred and no-scent control. This pattern argues against a content-specific spindle effect of olfactory stimulation per se, and we interpret the within-condition decreases as reflecting a small, generic micro-perturbation associated with the act of stimulation (airflow, change in airstream sound or temperature).

In the current study, participants exhibited individual differences in perceived liking, valence, familiarity, intensity, and arousal across lavender- and peppermint-based blends, enabling the selection of “preferred” and “not-preferred” exemplars within relaxing/arousing categories. Although the preferred vs not-preferred contrast of slow-wave responses during NREM was not significant, numerically, there seemed to be greater changes in preferred compared to not-preferred conditions.

The difference in slow-wave response between arousing and relaxing odours has implications for the design of olfactory interventions. If the goal is to deepen NREM sleep, our data cautions against assuming that any pleasant or "calming" odour will do so, and supports a personalisation step that systematically excludes individually-arousing exemplars. If the goal is to manipulate cortical excitability — for example, in studies of sensory gating or memory consolidation — then arousing odours may provide a usable, short-acting probe of slow-wave dynamics.

Lastly, previous studies have employed a wide range of odour delivery methodologies^17,20,29^, each involving a trade-off between ecological validity and experimental stimulus control. Methods such as sprays, diffusers, or incense sticks provide a naturalistic mode of stimulation, but offer limited control over stimulus onset, duration, concentration, habituation and reproducibility. Conversely, highly controlled delivery systems such as olfactometers coupled with nasal masks or cannulas, allow precise regulation of stimulus timing, habituation and concentration, but are inherently more invasive and may interfere with the natural sleep environment. Hopper et al. described a portable, digitally controlled multi-channel device for rapid smell testing^43^. Hsieh et al. subsequently evaluated the self-administered digital SMELL-RS olfactory test in a 2026 preprint^44^. To our knowledge, the present study is the first to combine a non-invasive, contact-free delivery system, with precise, computer-controlled stimulus presentation, providing an ecologically yet highly controlled and reproducible approach for investigating the effects of olfactory stimulation during sleep.

### Limitations

The primary limitation of the study is the small sample size (n = 14) and number of trials for each condition which may have insufficient power for the preferred-vs-not-preferred contrast or for REM analyses. Secondly, the stimulus delivery schedule (30-s ON / 120-s OFF) may have been too short to detect longer-latency or cumulative effects, including HRV responses, which could unfold over minutes. Third, subjective odour ratings were collected on continuous scales, and the dichotomous classification into preferred versus non-preferred odours represents a methodological simplification of what is inherently a multidimensional and continuous perceptual space. Future analysis should therefore investigate whether the magnitude of sleep-related effects scales with individual perceptual dimensions (e.g., liking, valence, arousal, or familiarity), rather than relying solely on categorical contrasts. Moreover, the physiological responses acquired during the personalization procedure suggest that odour perception is characterized by complex interactions between subjective perceptual dimensions and autonomic responses. Integrating these multidimensional behavioural and physiological profiles may provide a more refined understanding of how individual odour characteristics shape sleep-related neurophysiological responses. Fourth, although we demonstrate, that slow-wave activity can be modulated using a non-invasive, contact-free odour delivery approach, the stimulation protocol relied on fixed delivery parameters and did not account for inherent physiological or environmental variability, including changes associated with participants’ movements during sleep. Future closed-loop systems could continuously adapt odour concentration, timing, or other delivery parameters based on physiological responses (e.g., breathing phase, changes in HRV, sleep phase) and environmental sensor readings, thereby maintaining more consistent olfactory stimulation and potentially enhancing sleep-related effects. Finally, we did not assess waking outcomes such as daytime alertness, mood, or memory the following day; whether the EEG effects we describe translate into functionally meaningful differences remains an open question. However, the principal strengths of this study are the within-subject design with a no-scent control, the use of clinical AASM-compliant polysomnography, the explicit odour personalisation step, and an odour delivery system with precise ON/OFF timing.

### Future directions

Future work should extend the protocol to multi-night designs and adequately powered sample sizes, increase REM trial yield (for example by reducing the number of conditions), test alternative ON/OFF schedules to probe dose-response and adaptation, selective NREM/REM stimulation, and incorporate next-day cognitive and mood outcomes. Furthermore, future studies should investigate whether personalized odour delivery during sleep can improve sleep quality. Phase-coupling analyses between EEG and respiratory measurements would also be interesting and should be performed in the future, since odour delivery to the nose is gated by inspiration and slow-wave activity is itself respiration-modulated. Finally, the candidate use of arousing odours as a non-pharmacological probe of slow-wave activity in clinical populations merits exploration.

## Conclusions

In healthy young adults, brief and repeated personalised olfactory stimulation during a single overnight sleep opportunity produced an odour-dependent modulation of NREM slow-wave activity distributed across frontal-central cortices. Specifically, arousing odours were associated with a reduction in slow-wave activity, while relaxing odours showed an opposite direction although this was not significant. A concurrent increase in LF power was found for not-preferred arousing odours, potentially indicating increased arousal. These findings establish the feasibility of within-night, trial-based olfactory probing of the sleep EEG, identify slow-wave activity as a tractable target for sensory modulation during sleep, and support a more systematic inclusion of individual odour preference in the design of olfactory sleep interventions.

## Acknowledgments.

We thank the participants who took part in the study, and Kate Ward of the Surrey Clinical Research Facility, for her support during recruitment and screening of participants. We also thank Tegan Ward and Jasmine Ramble for their help with the study conduct and data processing. For the purpose of open access, the author has applied a CC BY public copyright license to any Author Accepted Manuscript version arising from this submission.

## Trial registration

Mechanistic study; not registered, as no clinical health outcome was assessed. The protocol is available from the corresponding authors on reasonable request.

## Author contributions

Conceptualisation: C.d.M.., V.J., Hynt, M.M.P,, D-J.D. Methodology and protocol: C.d.M., V.J., M.M.P, H.H., Hynt, D-J.D. Data acquisition: C.d.M., M.M.P, Hynt, Analysis: V.J., M.M.P, E.C. Writing - original draft: C.d.M., V.J. Writing - review and editing: all authors. Supervision: C.d.M., D-J.D. *(authors to confirm before submission)*.

## Data availability

De-identified participant-level data can be made available from the corresponding author on reasonable request, in line with sponsor agreements and ethical approval. Analysis code will be made openly available upon publication.

## Supplementary materials

- Supplementary Table 1. Perceived valence, arousal, intensity, familiarity and liking ratings and physiological metrics extracted during the personalisation phase.
- Supplementary Table 2. Selected odours per condition, per participant.
- Supplementary Table 3. Frequencies of sinusoid signal used to encode stimulation conditions.
- Supplementary Table 4. Linear mixed-effect models output of personalisation phase data.
- Supplementary Table 5. Post hoc of significant effects and interactions of the personalisation phase analyses.
- Supplementary Table 6. Per-participant trial counts during NREM sleep, by condition.
- Supplementary Table 7. Per-participant trial counts during REM sleep, by condition.
- Supplementary Table 8. Test statistic for the linear mixed effects model power_change (1-2 Hz) ∼ condition + (1 | participant) for the effect of condition for each electrode
- Supplementary Table 9. Paired t-test statistic for the pairwise comparison of slow wave activity (averaged across F3, F4, C4) changes between conditions
- Supplementary Table 10. Descriptive statistics, one-sample t-test statistic and effect size for slow wave activity changes (averaged across F3, F4, C4), by condition
- Supplementary Table 11. Test statistic for the linear mixed effects model power_change (11-16 Hz) ∼ condition + (1 | participant) for the effect of condition for each electrode
- Supplementary Table 12. Descriptive statistics, one-sample t-test statistic and effect size for spindle power changes (averaged across F3, F4, C4), by condition
- Supplementary Table 13. Test statistic for the linear mixed effects model power_change (1-2 Hz) ∼ category * preference + (1 | participant) for the effects of category (arousing/relaxing), preference (preferred/not preferred) and their interaction for each electrode
- Supplementary Table 14. Paired t-test statistic for the pairwise comparison of slow wave activity changes (at F4) between conditions
- Supplementary Table 15. Test statistic for the linear mixed effects model HRV metric ∼ condition + (1 | participant) for the effect of condition
- Supplementary Table 16. Descriptive statistics, one-sample t-test statistic and effect size for AVNN changes, by condition
- Supplementary Table 17. Descriptive statistics, one-sample t-test statistic and effect size for HF power changes, by condition
- Supplementary Table 18. Descriptive statistics, one-sample t-test statistic and effect size for LF power, by condition

## References

1. Buysse DJ. Sleep health: can we define it? Does it matter? Sleep. 2014; 37 (1): 9–17. doi:10.5665/sleep.3298.

2. Cappuccio FP, D’Elia L, Strazzullo P, Miller MA. Sleep duration and all-cause mortality: a systematic review and meta-analysis of prospective studies. Sleep. 2010; 33 (5): 585–592. doi:10.1093/sleep/33.5.585.

3. Krause AJ, Ben Simon E, Mander BA, et al. The sleep-deprived human brain. Nat Rev Neurosci. 2017; 18 (7): 404–418. doi:10.1038/nrn.2017.55.

4. Riemann D, Espie CA, Altena E, et al. The European Insomnia Guideline: an update on the diagnosis and treatment of insomnia 2023. J Sleep Res. 2023; 32 (6): e14035. doi:10.1111/jsr.14035.

5. Vernet-Maury E, Alaoui-Ismaili O, Dittmar A, Delhomme G, Chanel J. Basic emotions induced by odorants: a new approach based on autonomic pattern results. J Auton Nerv Syst. 1999; 75 (2-3): 176–183. doi:10.1016/S0165-1838(98)00168-4.

6. Bensafi M, Rouby C, Farget V, Bertrand B, Vigouroux M, Holley A. Psychophysiological correlates of affects in human olfaction. Neurophysiol Clin. 2002; 32 (5): 326–332. doi:10.1016/S0987-7053(02)00339-8.

7. Glass ST, Lingg E, Heuberger E. Do ambient urban odors evoke basic emotions? Front Psychol. 2014; 5: 340. doi:10.3389/fpsyg.2014.00340.

8. Delplanque S, Grandjean D, Chrea C, et al. Emotional processing of odors: evidence for a nonlinear relation between pleasantness and familiarity evaluations. Chem Senses. 2008; 33 (5): 469–479. doi:10.1093/chemse/bjn014.

9. He W, Boesveldt S, de Graaf C, de Wijk RA. Dynamics of autonomic nervous system responses and facial expressions to odors. Front Psychol. 2014; 5: 110. doi:10.3389/fpsyg.2014.00110.

10. Licon CC, Manesse C, Dantec M, Fournel A, Bensafi M. Pleasantness and trigeminal sensations as salient dimensions in organizing the semantic and physiological spaces of odors. Sci Rep. 2018; 8 (1): 8444. doi:10.1038/s41598-018-26510-5.

11. Gaeta G, Wilson DA. Reciprocal relationships between sleep and smell. Front Neural Circuits. 2022; 16: 1076354. doi:10.3389/fncir.2022.1076354.

12. Linck VM, da Silva AL, Figueiró M, et al. Inhaled linalool-induced sedation in mice. Phytomedicine. 2009; 16 (4): 303–307. doi:10.1016/j.phymed.2008.08.001.

13. Raudenbush B, Koon J, Smith J, Zoladz P. Effects of odorant administration on objective and subjective measures of sleep quality, post-sleep mood and alertness, and cognitive performance. N Am J Psychol. 2003; 5 (2): 181–192.

14. Goel N, Lao RP. Sleep changes vary by odor perception in young adults. Biol Psychol. 2006; 71 (3): 341–349. doi:10.1016/j.biopsycho.2005.07.004.

15. Vitinius F, Hellmich M, Matthies A, et al. Feasibility of an interval, inspiration-triggered nocturnal odorant application by a novel device: a patient-blinded, randomised crossover, pilot trial on mood and sleep quality of depressed female inpatients. Eur Arch Otorhinolaryngol. 2014; 271 (9): 2443–2454. doi:10.1007/s00405-013-2873-6.

16. Schafer L, Schellong J, Hahner A, et al. Nocturnal olfactory stimulation for improvement of sleep quality in patients with posttraumatic stress disorder: a randomized exploratory intervention trial. J Trauma Stress. 2019; 32 (1): 130–140. doi:10.1002/jts.22359.

17. Amores J, Dotan M, Maes P. Development and study of Ezzence: a modular scent wearable to improve wellbeing in home sleep environments. Front Psychol. 2022; 13: 791768. doi:10.3389/fpsyg.2022.791768.

18. Ko LW, Su CH, Yang MH, Liu SY, Su TP. A pilot study on essential oil aroma stimulation for enhancing slow-wave EEG in sleeping brain. Sci Rep. 2021; 11 (1): 1078. doi:10.1038/s41598-020-80171-x.

19. Goel N, Kim H, Lao RP. An olfactory stimulus modifies nighttime sleep in young men and women. Chronobiol Int. 2005; 22 (5): 889–904. doi:10.1080/07420520500263276.

20. Perl O, Arzi A, Sela L, et al. Odors enhance slow-wave activity in non-rapid eye movement sleep. J Neurophysiol. 2016; 115 (5): 2294–2302. doi:10.1152/jn.01001.2015.

21. Rasch B, Buchel C, Gais S, Born J. Odor cues during slow-wave sleep prompt declarative memory consolidation. Science. 2007; 315 (5817): 1426–1429. doi:10.1126/science.1138581.

22. Rihm JS, Sollberger SB, Soravia LM, Rasch B. Re-presentation of olfactory exposure therapy success cues during non-rapid eye movement sleep did not increase therapy outcome but increased sleep spindles. Front Hum Neurosci. 2016; 10: 340. doi:10.3389/fnhum.2016.00340.

23. Rihm JS, Diekelmann S, Born J, Rasch B. Reactivating memories during sleep by odors: odor specificity and associated changes in sleep oscillations. J Cogn Neurosci. 2014; 26 (8): 1806–1818. doi:10.1162/jocn_a_00579.

24. Shanahan LK, Gjorgieva E, Paller KA, Kahnt T, Gottfried JA. Odor-evoked category reactivation in human ventromedial prefrontal cortex during sleep promotes memory consolidation. eLife. 2018; 7: e39681. doi:10.7554/eLife.39681.

25. Sanchez-Corzo A, Baum DM, Irani M, et al. Odor cueing of declarative memories during sleep enhances coordinated spindles and slow oscillations. Neuroimage. 2024; 287: 120521. doi:10.1016/j.neuroimage.2024.120521.

26. Schredl M, Atanasova D, Hormann K, Maurer JT, Hummel T, Stuck BA. Information processing during sleep: the effect of olfactory stimuli on dream content and dream emotions. J Sleep Res. 2009; 18 (3): 285–290. doi:10.1111/j.1365-2869.2009.00737.x.

27. Okabe S, Fukuda K, Mochizuki-Kawai H, Yamada K. Favorite odor induces negative dream emotion during rapid eye movement sleep. Sleep Med. 2018; 47: 72–76. doi:10.1016/j.sleep.2018.03.026.

28. Sabiniewicz A, Zimmermann P, Ozturk GA, Warr J, Hummel T. Effects of odors on sleep quality in 139 healthy participants. Sci Rep. 2022; 12 (1): 17165. doi:10.1038/s41598-022-21371-5.

29. Li Z, Gerami-Manesch JC, Hoehnel LM, Warr J, Haehner A, Hummel T. Effects of nighttime odor exposure and delivery methods on subjective sleep quality in healthy adults. Sci Rep. 2025; 15 (1): 32452. doi:10.1038/s41598-025-18075-x.

30. Martinec Novakova L, Miletinova E, Klikova M, Buskova J. Nocturnal exposure to a preferred ambient scent does not affect dream emotionality or post-sleep core affect valence in young adults. Sci Rep. 2024; 14 (1): 10369. doi:10.1038/s41598-024-60226-z.

31. Johns MW. A new method for measuring daytime sleepiness: the Epworth sleepiness scale. Sleep. 1991; 14 (6): 540–545. doi:10.1093/sleep/14.6.540.

32. Buysse DJ, Reynolds CF 3rd, Monk TH, Berman SR, Kupfer DJ. The Pittsburgh Sleep Quality Index: a new instrument for psychiatric practice and research. Psychiatry Res. 1989; 28 (2): 193–213. doi:10.1016/0165-1781(89)90047-4.

33. Netzer NC, Stoohs RA, Netzer CM, Clark K, Strohl KP. Using the Berlin Questionnaire to identify patients at risk for the sleep apnea syndrome. Ann Intern Med. 1999; 131 (7): 485–491. doi:10.7326/0003-4819-131-7-199910050-00002.

34. Nordin S, Brämerson A, Murphy C, Bende M. A Scandinavian adaptation of the Multi-Clinic Smell and Taste Questionnaire: evaluation of questions about olfaction. Acta Otolaryngol. 2003; 123 (4): 536–542. doi:10.1080/00016480310001411.

35. Carney CE, Buysse DJ, Ancoli-Israel S, et al. The consensus sleep diary: standardizing prospective sleep self-monitoring. Sleep. 2012; 35 (2): 287–302. doi:10.5665/sleep.1642.

36. Gillberg M, Kecklund G, Akerstedt T. Relations between performance and subjective ratings of sleepiness during a night awake. Sleep. 1994; 17 (3): 236–241. doi:10.1093/sleep/17.3.236.

37. Bond A, Lader M. The use of analogue scales in rating subjective feelings. British Journal of Medical Psychology. 1974; 47 (3): 211–218. doi:10.1111/j.2044-8341.1974.tb02285.x.

38. Parrott AC, Hindmarch I. The Leeds Sleep Evaluation Questionnaire in psychopharmacological investigations - a review. Psychopharmacology (Berl). 1980; 71 (2): 173–179. doi:10.1007/BF00434408.

39. Badia P, Wesensten N, Lammers W, Culpepper J, Harsh J. Responsiveness to olfactory stimuli presented in sleep. Physiol Behav. 1990; 48 (1): 87–90. doi:10.1016/0031-9384(90)90266-7.

40. Carskadon MA, Herz RS. Minimal olfactory perception during sleep: why odor alarms will not work for humans. Sleep. 2004; 27 (3): 402–405. doi:10.1093/sleep/27.3.402.

41. Guruswamy Ravindran KK. SSRC_SleepStatistics. Version V1.0 [Computer software]. Zenodo; 2024. doi:10.5281/zenodo.13224973.

42. Leach S, Sousouri G, Huber R. ‘High-Density-SleepCleaner’: An open-source, semi-automatic artifact removal routine tailored to high-density sleep EEG. J Neurosci Methods. 2023; 391: 109849. doi:10.1016/j.jneumeth.2023.109849.

43. Hopper R, Popa D, Maggioni E, et al. Multi-channel portable odor delivery device for self-administered and rapid smell testing. Commun Eng. 2024; 3 (1): 141. doi:10.1038/s44172-024-00286-1.

44. Hsieh JW, Dougherty M, Poulopoulou A, et al. SMELL-RS: A Self-administered, Digital Test for Olfactory Dysfunction that is Rapid, Reliable, and Accurate. medRxiv [Preprint]. Posted March 31, 2026. doi:10.64898/2026.03.28.26349316.

