## Supplementary materials for "Personalised olfactory stimulation during sleep modulates slow-wave activity during non-rapid eye movement sleep"

### Scent delivery device setup

An odour delivery device was used to deliver odourised air to the participants (Supplementary Fig. 1). The device was developed by Hynt Labs Ltd. (formerly OW Smell Made Digital Ltd.) and the technology is described by Hsieh et al. 2026. Liquid odourant is contained on a sponge material within a set of six scent capsules. Odourised air from the headspace of the capsules was transported to the ambient environment around the participants through Teflon pipes. The use of individual outlet pipes avoids cross-contamination between odours.

To improve the odour dispersion, the outlets of the pipes carrying the odourised air were mechanically swung using a motorised actuator over an angular range of ± 45°, see Supplementary Fig. 2. The outlets were located at a distance of approximately 50 cm away from the participant. A Python app running on a laptop was used to trigger the odour delivery and mechanical actuation.

Prior to the study, a number of characterisation and perceptual tests were performed to verify the efficiency of the odour delivery. Variations in the odourised airflow rate can affect the results of perceptual tests. Initial tests were therefore undertaken with a flow sensor (Siargo model FS4308) to check the magnitude and uniformity of the airflow. The channel-to-channel flow rates show an average outflow rate of 3.5 L/min and a maximum deviation from the mean of ± 5%.

To verify the odour delivery, odour from the outlets was directed towards a photo-ionisation detector (Ion Science Mini PID HS) positioned near the headboard of the bed. The PID is extremely sensitive to low levels of organic compounds (< 3 ppm level) and the detected signal yielded a pulse after the start of the odour delivery, as shown in Supplementary Fig. 3a & Supplementary Fig. 3b. Detected odour intensity peaked after an average latency of 26.5 s and odour intensity gradually decayed to low levels < 90 s after the end of odour delivery. Some temporal variations in odour intensity are likely to be caused by random air currents. Perceptual tests were also done with six participants to record the perceived latency and duration of the stimuli. For these tests, the study participants lay on the bed in the darkened sleep cubicle and were instructed to press a key on a keyboard as soon as they detected an odour, and to release the key once they could no longer perceive it. For the 12 odour stimuli used in this study, the average perceived latency = 7.2 s (SD = 2.2 s) and duration = 38.1 s (SD = 5 s).

### Personalisation phase

**Physiological data acquisition.**

Skin conductance (SC) and photoplethysmography (PPG) were recorded continuously using a Shimmer3R GSR+ sensor with a sample rate of 100 Hz. The two Ag/AgCl electrodes for SC recording were attached to the distal phalanges of the middle and ring fingers of the non-dominant hand. A PPG sensor integrated in the Shimmer device was placed on the earlobe of the same side. In addition, participants placed the index finger of their non-dominant hand on an auxiliary PPG sensor (DFRobot Gravity), connected via Arduino to the acquisition laptop, which also recorded data via RealTerm with a sample rate of 100 Hz.

**Physiological data preprocessing.**

Skin conductance (SC) and photoplethysmography (PPG) signals were segmented into 20 s epochs corresponding to the duration of each odour presentation (from odour onset to odour offset). Due to minor timing discrepancies between acquisition systems, epoch lengths were standardized by trimming or extending segments where necessary before analysis.

**Photoplethysmography.**

PPG signals acquired from both the Shimmer3 sensor and the auxiliary DFRobot sensor were analysed using custom Python scripts based on the HeartPy toolbox. Signals were first band-pass filtered (third-order Butterworth, 0.5–3.5 Hz), scaled, and subjected to peak enhancement (two iterations) prior to heartbeat detection and HRV analysis. HeartPy was then used to identify pulse peaks and derive beat-to-beat intervals and standard HRV metrics. Trials for which reliable peak detection could not be achieved were automatically flagged by HeartPy and excluded from further analyses.

Extracted HRV measures included heart rate (bpm), mean interbeat interval (IBI), standard deviation of normal-to-normal intervals (SDNN), standard deviation of successive differences (SDSD), root mean square of successive differences (RMSSD), proportion of successive intervals differing by more than 20 ms (pNN20) and 50 ms (pNN50), heart rate median absolute deviation (HR MAD), Poincaré plot-derived indices (SD1, SD2, and SD1/SD2 ratio), and respiratory rate.

**Skin conductance.**

Skin conductance data were processed using the Ledalab toolbox (MATLAB) employing Continuous Decomposition Analysis (CDA). Signals were downsampled to 50 Hz (by a factor of two) and smoothed using a moving-average filter (20-sample window) before decomposition into tonic and phasic components. Event markers were used to define three event-related epochs corresponding to three phases of each trial: a 3 s countdown preceding stimulus onset, the 20 s odour exposure period, and the subsequent subjective rating period. The rating period was untimed, and participants were given as much time as needed to provide their responses. CDA was performed on the continuously recorded signal, and event-related epochs were subsequently extracted relative to the experimental markers. The main analyses focused on the odour exposure window (20 s; odour onset to odour offset). The countdown period was not used as pre stimulus baseline because it could have elicited anticipatory responses, while the rating period was excluded because it required participants to move the hand and the mouse, which could have introduced movement related artifacts in the physiological signal.

From the CDA output, standard indices of autonomic activity were extracted only for the 20 s stimulus window, including tonic skin conductance level (SCL), phasic skin conductance responses (SCRs), and SCR amplitude measures. All procedures followed established guidelines for SCR decomposition and analysis as implemented in Ledalab (see Gatti et al., 2018 for details on SCR preprocessing and CDA implementation).

**Supplementary figures**

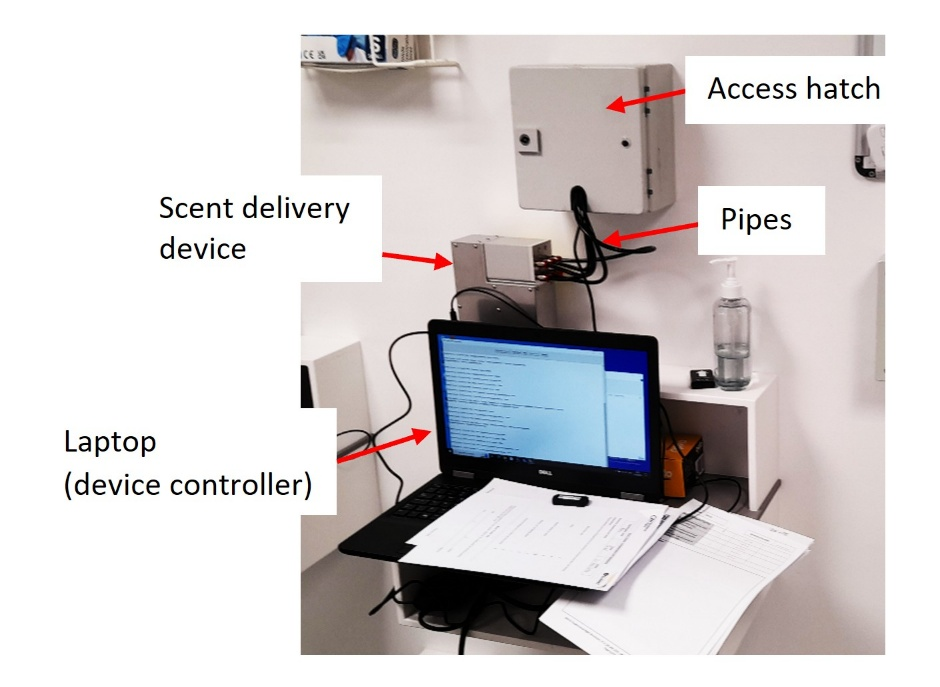

**Supplementary Figure 1.** Scent delivery device and computer control system. Pipes carrying the odourised air are fed into the sleep cubicle.

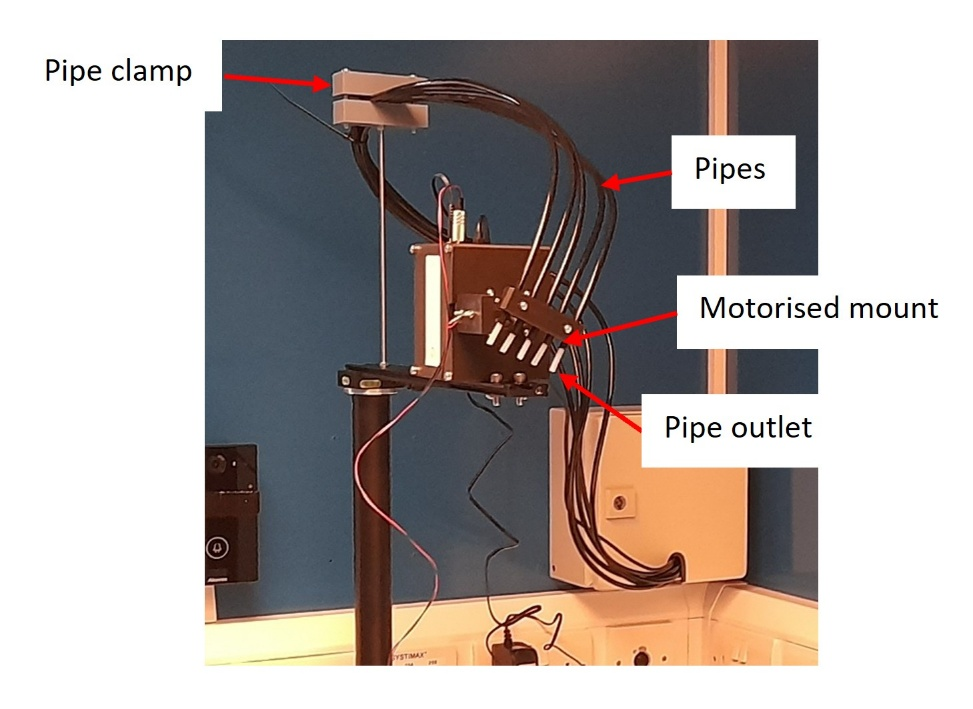

**Supplementary Figure 2.** Odour delivery arrangement inside the sleeping cubicle. Outlet pipes which direct odourised air towards the participant were swung using a motorised actuator to improve the odour dispersion.

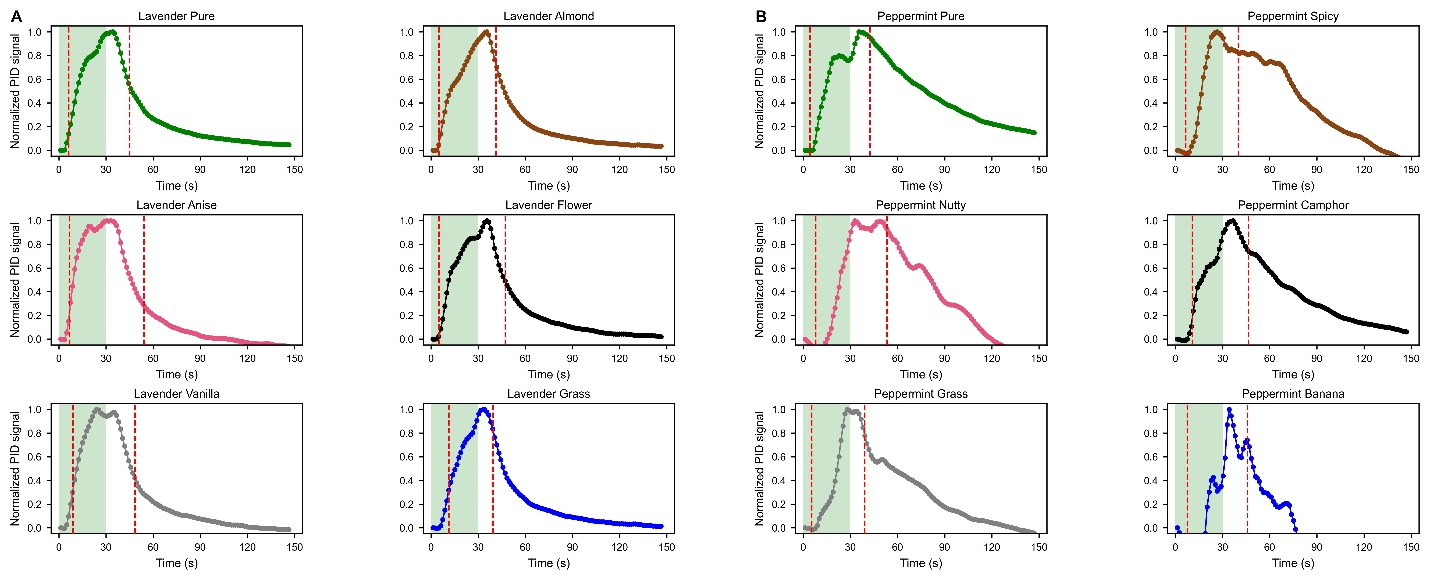

**Supplementary Figure 3.** Response of the PID sensor to odour delivery for the lavender base scents in A and peppermint base scents in B. The odour stimuli had a start time of 0 s and a duration of 30 s, shown by the green band. The dashed red lines indicate the average beginning and end of the time period during which n = 6 participants perceived the odour stimuli.

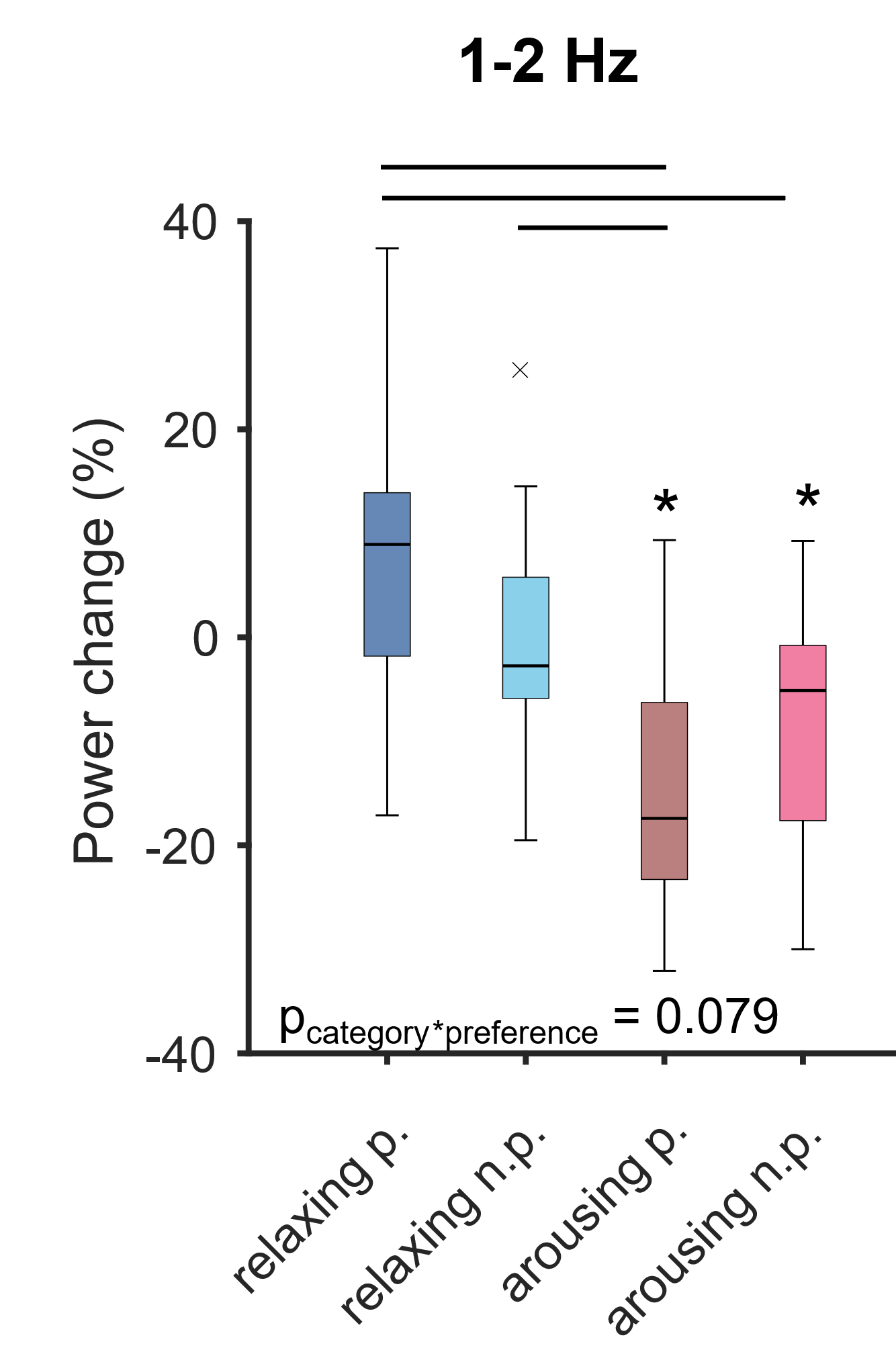

**Supplementary Figure 4.** Slow-wave (1-2 Hz) band-averaged power changes by condition (at electrode F4); the linear mixed effects model power_change ~ category * preference + (1 | participant) was computed for power changes within this frequency band. The p-value is shown for the trending interaction between category and preference. Stars denote significant deviations from zero (one-sample t-test, p< 0.05) and horizontal bars indicate significant pairwise comparisons (paired t-test, p< 0.05 solid line, fdr-corrected).

**References**

Hsieh, J.W., Dougherty, M., Poulopoulou, A., Blidariu, D., Senn, P., Hopper, R., Patel, D., Maggioni, E., Obrist, M., Vosshall, L.B. and Keller, A., 2026. SMELL-RS: A Self-administered, Digital Test for Olfactory Dysfunction that is Rapid, Reliable, and Accurate. medRxiv, pp.2026-03.

Gatti, E., Calzolari, E., Maggioni, E., & Obrist, M. (2018). Emotional ratings and skin conductance response to visual, auditory and haptic stimuli. Scientific data, 5, 180120. https://doi.org/10.1038/sdata.2018.120
